# Development and Evaluation of a Convolutional Neural Network for Binary Classification of Colorectal Cancer Histopathological Images

**DOI:** 10.64898/2026.12.27.777037

**Authors:** Ranita Basu, Bhupender Singh

## Abstract

Colorectal cancer (CRC) is one of the most common cancers in the world and early detection is an important factor in better clinical outcome. While histopathological examination is still one of the basic methods for colorectal cancer diagnosis, manually processing images in tissue is still a challenge because of the difference of the morphology in the tissue and the heterogeneity of the tumors. Automated histopathological image analysis has the potential to be achieved using deep learning, especially Convolutional Neural Networks (CNNs), which can detect complex morphological patterns in images. In the present study, a CNN based model for binary classification of colorectal histopathological images into Normal (NORM) and Tumor (TUM) category is developed and evaluated. The idea of transfer learning was adopted with the pre-trained network VGG16 as a feature extraction backbone, and a novel fully connected classification layer. For model development and performance evaluation, three publicly available datasets, namely the NCT-CRC-HE-100K, CRC-VAL-HE-7K, and LC25000 datasets were used.

During the evaluation of the saved model on an independent internal test set, the proposed model was evaluated with an accuracy of 96.40% and an ROC-AUC of 98.07%. The results on the LC25000 data set, however, showed a difference in the classification performance: an accuracy of 66.20%, the tumor sensitivity of 32.40% and an ROC-AUC of 0.970. Based on these findings, the transfer learning-based CNN architecture proposed in this study showed potential on colorectal cancer histopathological image classification, and the enhancement of tumor detection sensitivity and generalization across datasets is important.

## 1. Introduction

CRC is one of the most common gastrointestinal cancers in the world, and the second most common cancer in females and third most common in males. While some geographical regions and population groups are affected more than others, and there are differences in the incidence of CRC by age and sex, the global burden of CRC is expected to increase considerably, by about 80% by 2035. Major factors that contribute to this rising burden of disease are lifestyle changes, especially changes in diet. Approximately 70–80% of CRC cases occur sporadically, whereas a proportion of cases are associated with hereditary predisposition (Davri et al., 2022). CRC is a heterogeneous disease with several histological subsets that are characterized by variable histological features and molecular changes.

The process of colorectal cancer formation is a multistep process that relies on the gradual acquisition of genetic and epigenetic changes that drive the transformation of normal colorectal epithelial cells to malignant cells. There are molecular pathways that relate to the development of colorectal cancer, such as the chromosomal instability pathway, the microsatellite instability pathway and the epigenetic alterations pathway, which involve genes like APC, KRAS and TP53. (Noack & Langer, 2023) Most colorectal cancers are adenocarcinomas, which develop from the glandular epithelial cells in the lining of the colon or rectum. The morphological abnormalities found in these tumors are characteristic, such as irregular glandular architecture, nuclear pleomorphism, raised proliferation of cells and disorder among the regular organization of the cells. (Dekker et al., 2019) The chances of effective treatment and decreasing colorectal cancer-related mortality depend on early detection. Accurate pathological diagnosis is thus a key component of the diagnosis and clinical management of cancer.

The histological analysis of the specimen yields the most conclusive diagnosis of colorectal cancer. It involves examining tissue samples under a microscope to look for anomalies that could be signs of cancer. Histopathology is frequently used to assess cellular morphology and tissue architecture. It can be used to identify anomalies such as gland development, nuclear atypia, pleomorphism, and tumor cell invasion. (Nagtegaal et al., 2020). Although histopathological diagnosis is crucial, biopsy specimen interpretation is a talent that requires a great deal of competence. Variations in tumor shape, tissue heterogeneity, and staining can complicate diagnostic evaluation.

The ability of artificial intelligence (AI) to identify intricate patterns and perform automatic classification has led to an increase in its study in medical picture analysis. One branch of artificial intelligence (AI) that employs computational algorithms to identify patterns in data and generate predictions is machine learning (ML). Deep learning (DL), a branch of machine learning, employs a multileveled neural network to learn representations directly from the input data, which minimizes the dependence on manually picked features. One kind of deep learning network that is particularly helpful for image processing is convolutional neural networks (CNNs). (LeCun et al., 2015)

Exploring automated approaches for histopathological image categorization is made possible by the growing application of artificial intelligence techniques in medical image analysis. The goal of the current study is to create a convolutional neural network-based model for the classification of colorectal cancer histopathology images due to the intricacy of the morphology of colorectal cancer tissue and the potential of deep learning in image identification.

## 2. Background study and Related Work

### 2.1 Review of Literature

Machine learning and deep learning methods have been widely explored for histopathology image analysis in colorectal cancer for their ability to automate the classification of tissues and support pathological diagnosis. Previous works focused mostly on using conventional machine learning algorithms such as support vector machines (SVM) and random forests with manually extracted morphological and textural features. Now, convolutional neural networks (CNN) is an efficient tool for directly learning complex spatial and morphological features from histopathological images. The use of CNN architectures such as VGG19, AlexNet, GoogLeNet and ResNet50 in colorectal cancer histological image analysis and prediction of patient survival is widely established. (Kather et al., 2019). Several artificial intelligence techniques are already significantly applied in colorectal cancer pathology including tumor classification, gland segmentation, and tumor microenvironment analysis (Thakur et al., 2020). Likewise, deep learning models are being increasingly used in diagnosing colorectal cancer, specifically in the classification of tissues and the detection of clinically relevant morphologic features. Recent works have focused on highly sophisticated architectures such as DenseNet, EfficientNet and transformer-based models to enhance the classification performance and computational efficiency. Nevertheless, factors like variability in datasets, overfitting, class imbalance and limited external validation continue to be significant factors in the creation of accurate computational models of colorectal cancer histopathological image analysis. (Davri et al., 2022)

### 2.2 Dataset Used

Three public datasets of hematoxylin and eosin (H&E) stained histopathology images were used. Only normal colon mucosa (NORM) and colorectal tumor (TUM) images were taken into account and thus considered as a binary classification problem. The list of datasets used for the study and the distribution of images are mentioned in Table 1.

**Table 1.** Distribution of Normal (NORM) and Tumor (TUM) Histopathological Images from the Datasets.

| **Dataset** | **Purpose** | **Total** | **Normal (NORM)** | **Tumor (TUM)** |
|---|---|---|---|---|
| **NCT-CRC-HE-100K** | Training | 7000 | 3500 | 3500 |
| **NCT-CRC-HE-100K** | Validation | 1500 | 750 | 750 |
| **NCT-CRC-HE-100K** | Internal Test | 1500 | 750 | 750 |
| **CRC-VAL-HE-7K** | Cross-Validation | 1974 | 741 | 1233 |
| **LC25000** | External Evaluation | 1000 | 500 | 500 |

**Table 2.** VGG16 Convolutional Layers Configuration.

| **Block** | **No. of Convolutional Layer** | **Filters** | **Output Size** |
|---|---|---|---|
| 1 | 2 | 64 | 112 × 112 × 64 |
| 2 | 2 | 128 | 56 × 56 × 128 |
| 3 | 3 | 256 | 28 × 28 × 256 |
| 4 | 3 | 512 | 14 × 14 × 512 |
| 5 | 3 | 512 | 7 × 7 × 512 |

#### NCT-CRC-HE-100K

The NCT-CRC-HE-100K is a publicly released set of 100,000 non-overlapping image patches of human CRC and normal tissue from the colon. (Kather et al., 2018) Histopathological slides stained with H&E were retrieved from the National Center for Tumor Diseases (NCT) Biobank, Heidelberg, Germany and the University Medical Center Mannheim (UMM) pathology archive to generate the images.

The dataset is composed of image patches with 0.5 microns per pixel (MPP) resolution and 224 × 224 pixels size. The images were color normalized by the Macenko method to reduce the differences in the staining intensity and the color consistency among the images. There are nine histological tissue categories in the original dataset - adipose tissue (ADI), background (BACK), debris (DEB), lymphocytes (LYM), mucus (MUC), smooth muscle (MUS), normal colon mucosa (NORM), cancer-associated stroma (STR) and colon adenocarcinoma (TUM).

#### CRC-VAL-HE-7K

The CRC-VAL-HE-7K data set consists of histopathological image patches of colorectal cancer and is independent of the NCT-CRC-HE-100K data set. (Kather et al., 2018) It includes 7,180 H&E stained image patches of 50 patients. Importantly, there is no overlap between patients in this dataset and the patients from the NCT-CRC-HE-100K dataset, thus allowing the evaluation of model performance on patient samples that were not used for training the model. The images, like NCT-CRC-HE-100K, are 224 × 224 pixels in size and resolution of 0.5 microns per pixel.

Both the dataset comprises nine different histological tissue types; for the present study, images belonging to the NORM and TUM categories were selected to develop a binary classification model. Normal colonic mucosal tissue is from the NORM category, while the epithelial tissue of colorectal adenocarcinoma is from the TUM category.

#### LC25000

The Lung and Colon Cancer Histopathological Image Dataset (LC25000), is a publicly available dataset containing 25000 color histopathological images representing different types of lung and colon tissues. (Lc et al., n.d.) The dataset is divided into 5 categories with 5000 images in each category: Colon adenocarcinoma (colon_aca), non-cancerous colon cells (colon_n), Lung adenocarcinoma (lung_aca), Lung squamous cell carcinoma (lung_scc) and Benign lung tissue (lung_n). The pictures have a resolution of 768 × 768 pixels and are saved in JPEG format. The dataset contains pathological as well as normal histological tumor patterns that enable automated image classification methods to be developed.

The categories used for the present study were only those related to the colon. In particular, 500 images of normal colon tissue (colon_n) and 500 images of colon adenocarcinoma(colon_aca) were chosen, making a total of 1000 images.

### 2.3 Convolutional Neural Network

A kind of deep learning model that is widely used in image classification and processing is known as Convolutional Neural Network (CNNs). They represent spatial context between adjacent pixels in the image, to automatically learn meaningful image features from the learning image during training. CNNs are mainly composed of convolution and Pooling. Filters (kernels) in the convolution process scan over the input image and look for significant patterns and features. Pooling helps to reduce the spatial dimensions of the feature maps, thus reducing the computational complexity and helping to minimize overfitting. The resulting features are then fed to fully-connected layers, which are used for classification. CNNs are also extensively used in segmentation and medical image analysis. (Zhang et al., 2021) The performance of them is, however, highly data dependent and requires high computational resources and sometimes a lot of training time.

## 3. Methods

### 3.1 Proposed CNN Architecture

For histopathological image classification, a transfer learning based convolutional neural network approach was used. The backbone feature extraction was performed using the VGG16 architecture which is pre-trained on the ImageNet dataset (Arge & Mage, 2015) (Liu & Deng, 2015) VGG16 is a deep convolutional neural network that features 13 convolutional layers arranged in five convolutional blocks and has fully connected classification layers in the original architecture. The convolutional layers have filters of size 3 × 3, a stride of 1, and a padding of 1, with Rectified Linear Unit (ReLU) activation functions. After each convolutional block, max-pooling operations are performed in the spatial dimension with a window size of 2 × 2, which gradually down-sample the spatial dimension of the feature maps. The proposed approach features the pretraining of the VGG16 convolutional layers which were frozen during the training process, so that the learned features from the ImageNet data can be maintained. The aim was to develop a new fully connected classification layer for distinguishing between the two classes of interest, NORM and TUM, and train it.

We implemented this transfer learning strategy by leveraging the previously learned visual features, and fine-tuning the classification ability for histopathological image analysis. The model was run on Google Colab with GPU support using PyTorch deep learning framework.

### 3.2 Image Preprocessing

To render consistency and uniformity in the input data and also to make it suitable with the architecture of the pretrained VGG16, image pre-processing was performed. The following pre-processing operations were performed: To standardize the input images as having three channels (RGB), all of the images were converted to RGB. The images were resized to 224 x 224 pixels to ensure the expected input size for VGG16. The pixel value was normalized with the mean and standard deviation values of the ImageNet channels. The normalization parameters were: Mean: (0.485, 0.456, 0.406), Standard deviation: (0.229, 0.224, 0.225)

### 3.3 Feature Extraction using VGG16

The pre-trained VGG16 network served as a feature extractor to extract features from the histopathological images that are relevant to the problem. (Albashish et al., 2021) All the convolutional layers of the network were frozen during the training process. These layers were able to extract hierarchical image features such as edges, textures, patterns, and more elaborate image features representing tissue structures. The obtained feature representations were then fed into the newly introduced fully connected classification layer. The purpose of this classifier was to classify normal colon and colorectal tumor images. This approach froze the pretrained convolutional layers and reduced the number of trainable parameters and computational complexity and effectively employed feature extraction ability of the pretrained network.

The last feature map from the fifth convolutional block is of the shape 7 × 7 × 512. The currently designed fully connected classifier was fed a feature vector of 25,088 features derived from this feature map by flattening it into a one-dimensional feature vector. The original VGG16 classification network was replaced by a new fully connected classification network for a binary classification of normal and tumor histopathological images. The 25,088 features in the flattened feature vector were fed into the first fully connected layer of 256 neurons. A ReLU activation function was used to provide non-linearity in the classification process. To prevent overfitting, a dropout layer with 0.5 dropout rate was added after the first fully connected layer, and a random percentage of neurons were turned off during training. Last, a fully connected second layer with a single output neuron was added to obtain classification output. The output was the probability of an input image being in the TUM class with the application of the sigmoid activation function.

The proposed architecture is summarized in flowchart diagram presented below:

### 3.4 Training the Model and Hyperparameters Configuration

CNN model was trained with binary classification with Binary Cross-Entropy Loss with Logits. A loss function that performs the sigmoid activation function and binary cross-entropy calculation in a numerically stable manner.

Adam optimizer was used to train the trainable parameters of the classification layer. We used the initial learning rate 1×10^-4^ and the batch size of 32. If the validation loss did not improve after two epochs, then the learning rate was halved. Furthermore, an early stopping technique was used with patience set to 4 epochs to avoid overfitting and unnecessary training. Various maximum epochs (10, 20, 30, and 50) were used in training the model. All of these experimental configurations were run with the same random seed to ensure consistency. The model parameters corresponding to the minimum validation loss were kept for further testing.

### 3.5 Model Validation and Testing

To explore the classification performance and ability to generalize the trained CNN model, it was tested internally and using external datasets. After model training and validation, the CNN model selected was tested with an independent test set from the internal data. The test data were not fed to the model during the training phase and were tested to evaluate the classification performance on new images not previously seen during training. The model predictions were compared to the actual class labels to determine the evaluation metrics like accuracy, precision, recall, F1 score and confusion matrix.

### 3.6 Accuracy Prediction

The LC25000 dataset was used for another test of the initial trained CNN model. For this experiment, the selected 1,000 images (500 normal colon tissue images and 500 colon adenocarcinoma images) were used directly in the model. No retraining or fine-tuning was performed on the LC25000 images. Original model weights were preserved and the prediction compared to real class labels.

A confusion matrix and classification report were generated to assess the model performance to classify the images of normal and tumor tissue. In order to evaluate the discriminative power of the model at various classification thresholds, the ROC (receiver operating characteristic) curve was also plotted. A Wilson score method was used to calculate the 95% confidence interval for the classification accuracy. A 95% Wilson confidence interval is calculated for the classification accuracy from the evaluation in the LC25000. This interval gives an idea of the uncertainty of the accuracy observed from the number of samples correctly classified and the number of samples evaluated. (Wilson, 1927) This additional experiment gave an analysis of the performance of the original model on images of another set, without having to adapt the model further.

### 3.7 Performance Evaluation Metrics

The proposed CNN model was tested by employing several commonly used classification metrics. These metrics were chosen to be able to evaluate the model’s holistic classification of normal and tumor histopathological images.

In all evaluations the target class (TUM) was defined as positive class and the background class (NORM) as negative class.

The following evaluation metrics were used.

1. **Accuracy:** The accuracy is the percentage of the correctly classified images out of the total number of images (evaluated images). It is a general indicator of the performance of the classification. Accuracy= (TP+TN) / (TP+TN+FP+FN)
2. **Precision:** Precision is the number of images correctly classified as tumor divided by the total number of images classified as tumor. Precision= TP/(TP+FP)
3. **Recall (Sensitivity):** Recall, or sensitivity, is the percentage of all tumor images which are correctly predicted by the model. In medical image classification, it is crucial to represent the model’s ability to identify tumor-positive images. Recall= TP/(TP+FN)
4. **Specificity:** Specificity identifies the percentage of true normal images that are correctly identified as “normal”. Specificity= TN/(TN+FP)
5. **F1-Score:** F1-Score is the harmonic mean of precision and recall. It is a single figure that takes into account false positive and false negative predictions of the model. F1= 2× (Precision×Recall) / (Precision+Recall)

### 3.8 Confusion Matrix

The distribution of correct and incorrect predictions for the two classes was analyzed by means of a confusion matrix. It’s made up of four parts:

a. True Positive (TP): Tumor images correctly classified as Tumor.
b. True Negative (TN): When an image that is normal is correctly identified as normal.
c. False Positive (FP): Normal images that are misidentified as tumor.
d. False Positive (FP): Normal images erroneously diagnosed as tumors.

### 3.9 Receiver Operating Characteristic (ROC) Curve and Area Under the Curve (AUC)

To assess the classification performance of the model at various decision thresholds, the True Positive Rate (sensitivity) was plotted against the False Positive Rate (1 - specificity), resulting in a ROC curve. The Area Under the Curve (AUC) is a single indicator of the model’s performance at separating the two classes. The larger the AUC value, the better the ability to discriminate: a value of 1.0 means perfect discrimination.

### 3.10 Five-Fold Cross-Validation with Model Retraining

To study consistency and stability of CNN model when it is retrained on different subsets of the dataset, a separate 5-fold cross validation experiment was performed on the CRC-VAL-HE-7K dataset. The data set was split into 5 stratified folds with a similar class distribution across the folds for this experiment. The cross validation was done as follows: The data set was split into 5 roughly equal-stratified folds. For each iteration a single fold was set aside for testing and the remaining 4 folds were used for model development.

To ensure the four development folds, they were further split into a training and validation set in an 85:15 ratio. A new VGG16-based model, with weights pre-trained on ImageNet, was trained with the same training configuration. The maximum number of epochs used during the training of the model was 20 and the maximum training time was determined using early stopping. The trained model was tested on the reserved test fold. This process was done five times, each fold as a test set once. The final performance was reported within the mean and standard deviation of the evaluation metrics over the 5 folds. This experiment was used to gain another assessment of the performance of the model for various training and testing partitions.

## 4. Results & Discussion

### 4.1 Training and validation Result

During training and validation, the CNN Model performs as shown below: Loss and the accuracy curves are used to evaluate the training and validation performance of the proposed CNN model based on VGG16 architecture over 20 number of epochs. The goal was to study the learning behavior of the model and evaluate its generalization to unseen data. The training loss continually decreased with the training process, from about 0.2714 in epoch 1 to 0.0715 in epoch 20 (Fig.2). Likewise, the validation loss was reduced from around 0.1651 to 0.1039, which shows that the model is better on the validation data set.

**Fig. 1.**
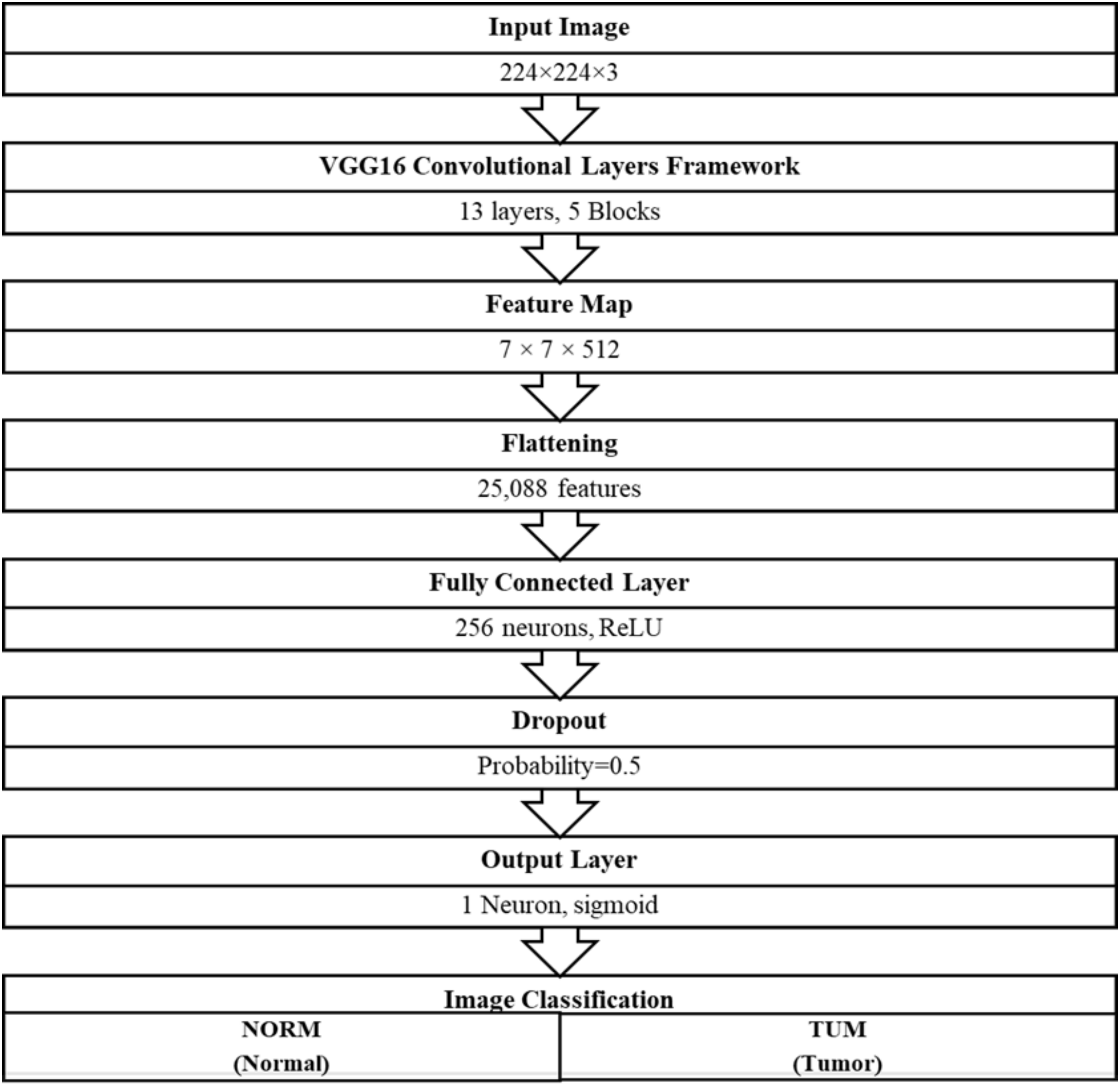
Dataflow Diagram of Proposed Architecture of the Binary Classification Model

**Fig 2.**
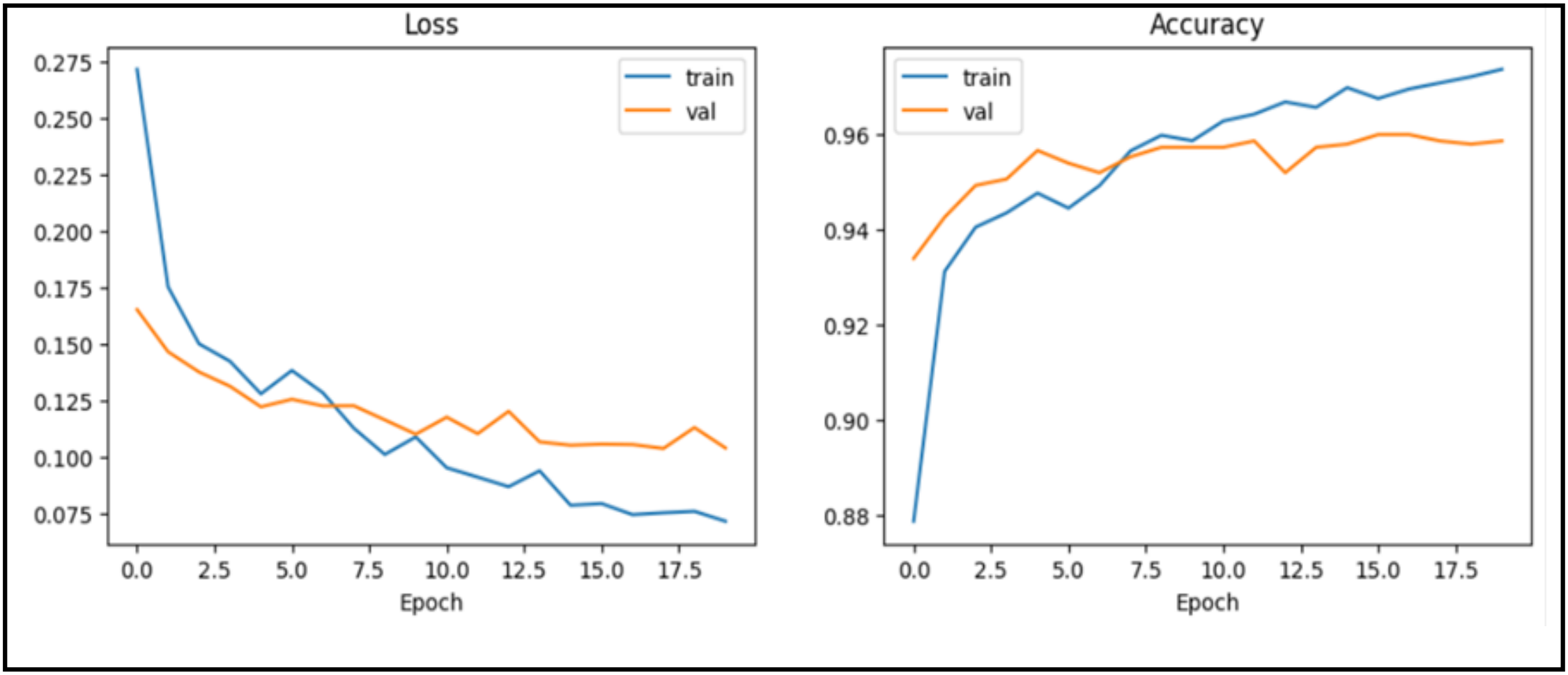
Training and Validation Loss and Accuracy Curves of the Proposed CNN Model

The accuracy of the training rose from 87.89% to 97.37%. The validation accuracy was also found to be improving in a gradual manner from 93.40% to around 95.87%. The accuracy curve and loss curve for the model validation showed a minor loss of accuracy and loss in later epochs but the overall performance was relatively stable. As the model was trained, the training accuracy slowly improved over the validation accuracy which is typical in the optimization of the model. The slightly lower accuracy difference between the training and validation sets, however, indicates that the model has not been overly fitted and therefore has maintained good generalization accuracy. The fact that such observations were made suggests that the pre-trained VGG16 network was able to learn relevant visual features from the histopathological images, and that the classification layer learned in the classification network can classify between the normal and tumor tissue patterns.

### 4.2. Evaluation of the CNN Model on the Test Dataset

The trained CNN model had been tested with an independent test set of 1500 histopathological images, which included 750 normal tissue (NORM) and 750 tumor tissue (TUM) images, in the final performance. The overall classification accuracy by the model was 96.40%, indicating its successful performance in the classification of normal and tumor histopathological images. The detailed classification performance is given in Table 3.

**Table 3.** Result of Classification Performance of the CNN model on the Test Dataset.

| **Class** | **Precision** | **Recall** | **F1 Score** |
|---|---|---|---|
| **NORM** | 95.31% | 97.60% | 96.44% |
| **TUM** | 97.54% | 95.20% | 96.36% |
| **Macro Average** | 96.43% | 96.40% | 96.40% |
| **Weighted Average** | 96.43% | 96.40% | 96.40% |

The classification report shows that the model’s precision, recall and F1 score for the class NORM are 95.31%, 97.60% and 96.44% respectively. The percentages were 97.54%, 95.20%, and 96.36% for the TUM class, respectively. Balanced F1 scores of the two classes show the model was able to consistently distinguish between both normal and tumor tissue samples. Moreover, the model of the TUM class had a relatively low number of false-positive tumor predictions, as it is more precise.

The confusion matrix shown in Fig. 3 gives more information about the classification results. 750 images of normal tissue were correctly classified as NORM, with 18 incorrectly predicted as TUM. The same goes for the 750 images of tumor tissue, of which 714 were identified as TUM and 36 were misclassified as NORM. If TUM is considered as positive class, the model has the sensitivity of 95.20% and specificity of 97.60%. The results demonstrate that the model was able to identify most of the tumor samples while having a high accuracy of normal tissue sample identification.

**Fig. 3.**
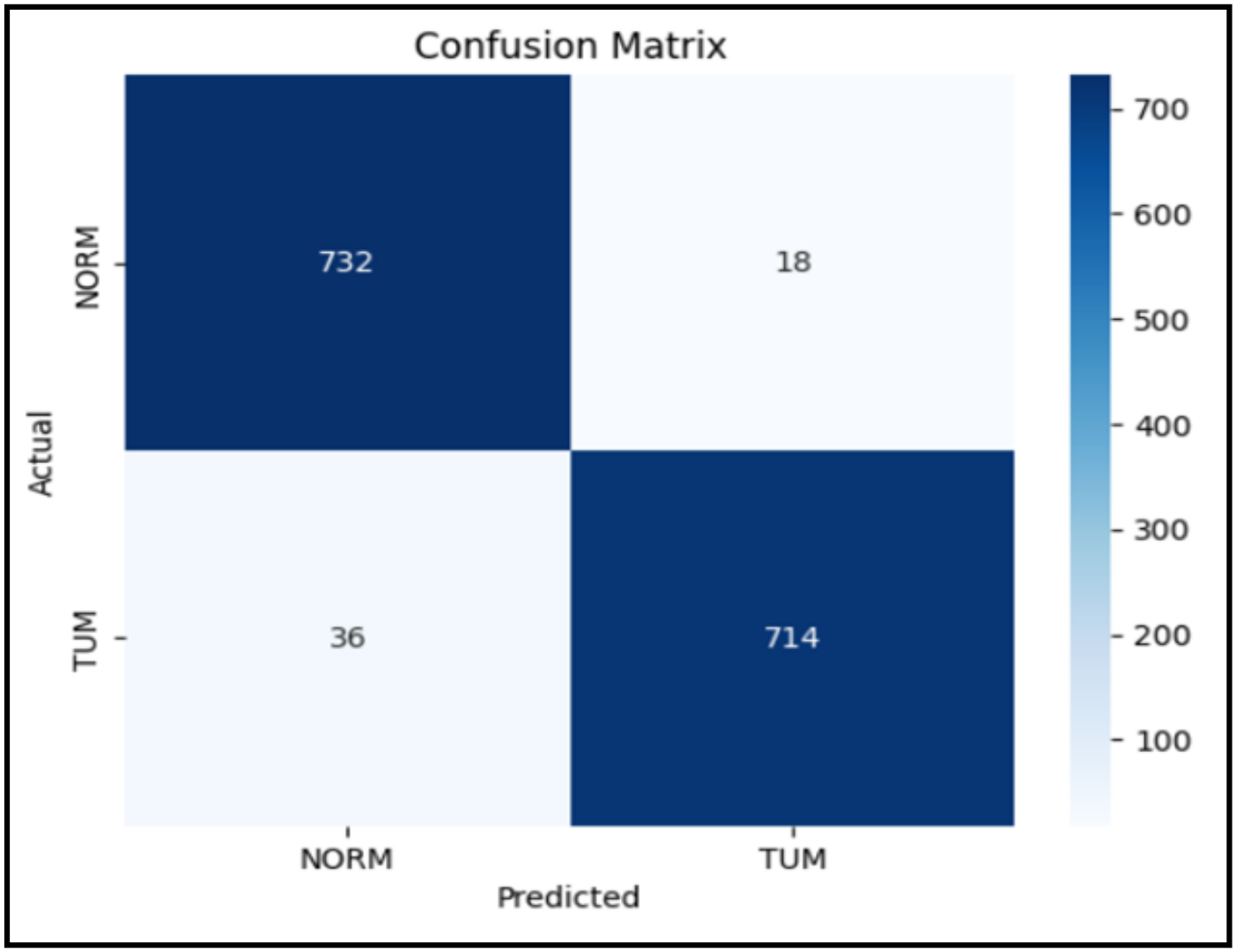
Confusion Matrix Showing the Ability of Classification of the CNN Model on Test Dataset

**Fig 4.**
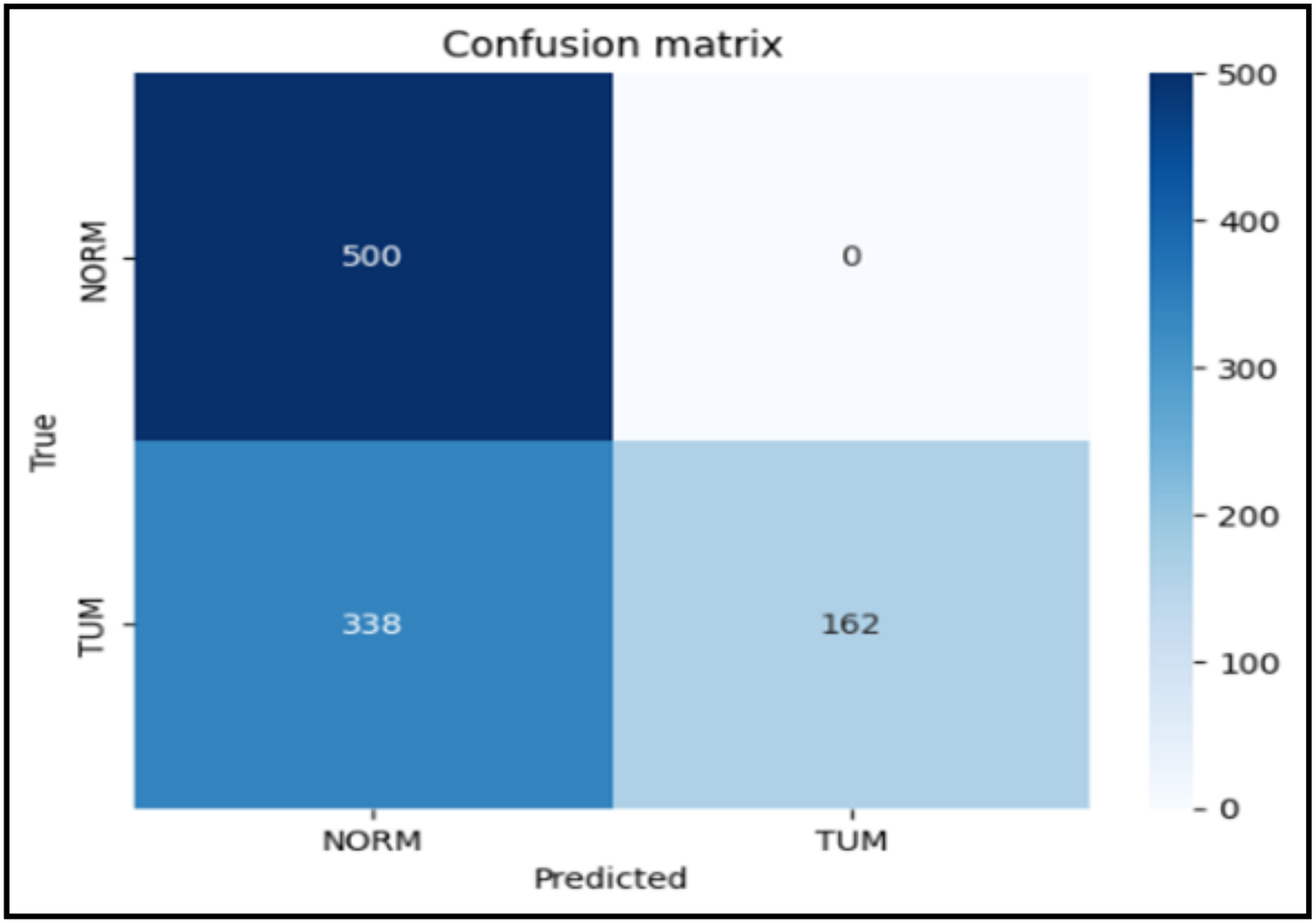
Confusion Matrix Showing the Ability of Classification of Normal (NORM) and Tumor (TUM) Histopathological Images by the CNN Model on Random Dataset

**Fig. 5.**
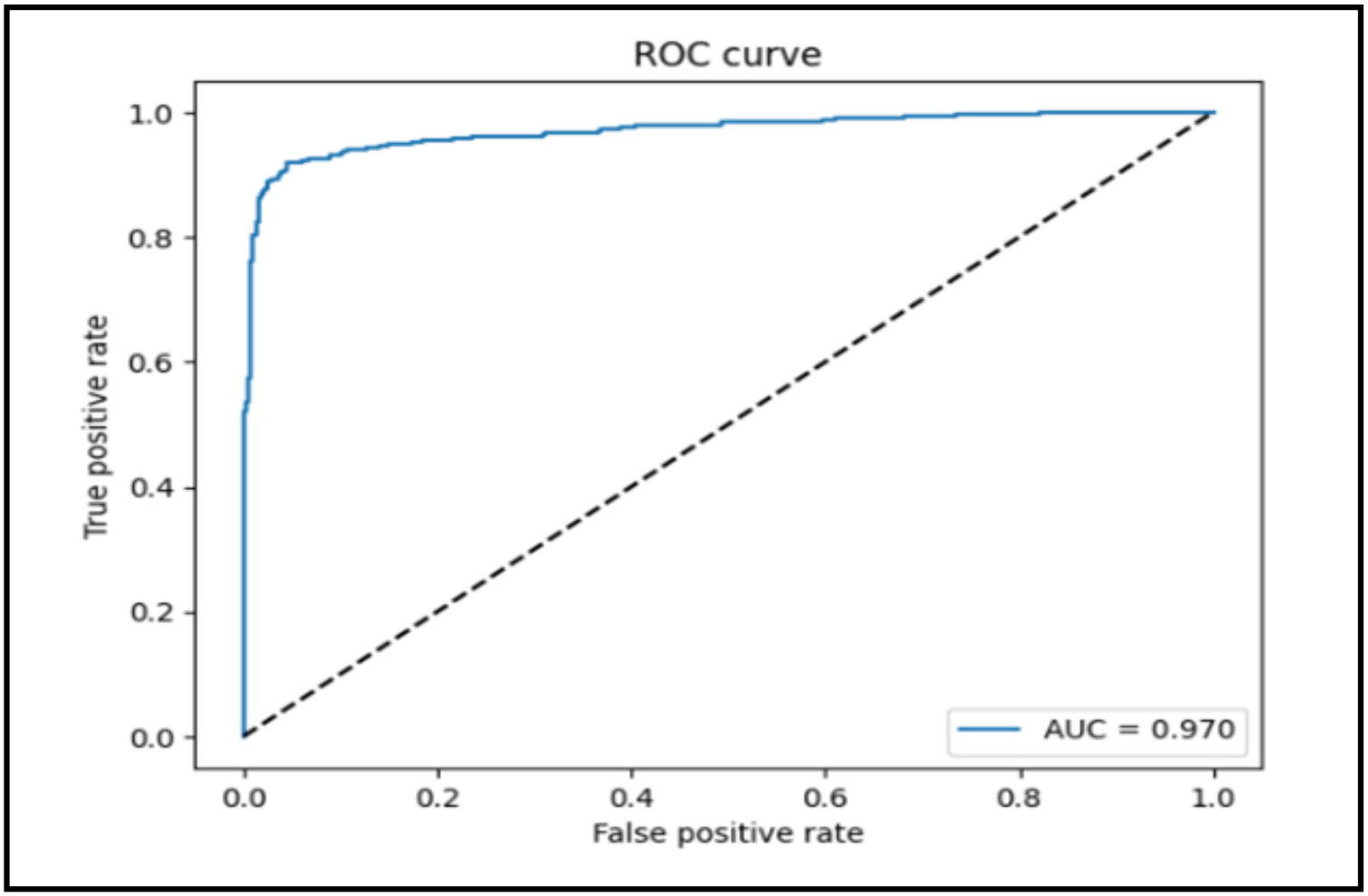
Receiver Operating Characteristic (ROC) Curve showing the classification performance of the CNN Model on the Random Test Set

The results indicate that the transfer learning method with the pretrained VGG16 architecture is a promising technique to derive discriminative features from histopathological images and classify normal and colorectal tumor tissues binary.

### 4.3 Unseen Test Set Evaluation

A separate test set [LC25000] of 1000 images (500 normal, 500 tumor) was used to test the CNN model. The ROC curve showed that the AUC was 0.970 for all classification thresholds, which is very high and showed excellent discriminatory ability. The selected classification threshold, however, resulted in a model accuracy of 66.20% and a tumor sensitivity of 32.40% and normal tissue specificity of 100%. The confusion matrix revealed that all the normal images were correctly classified while 338 images of tumor were misclassified as normal images. The results show that although this model had a high AUC, it had low sensitivity for detecting the tumor, which suggests the need for further tuning of the thresholds and testing of the performance of the model.

### 4.4 Result of Five-Fold Cross-Validation using CRC-VAL-HE-7K

The saved CNN model was tested on the independent CRC-VAL-HE-7K data set, with 5 stratified folds without retraining or fine-tuning the CNN models. The model achieved a mean accuracy of 93.31% ± 1.75%, balanced accuracy of 93.00% ± 1.78%, F1-score of 94.62% ± 1.42% and ROC-AUC of 98.07% ± 0.61% as shown in Table 4.

**Table 4.** Fold-Wise Performance of Saved CNN Model without Retraining.

| **Fold** | **Accuracy (%)** | **Balanced Accuracy (%)** | **F1 score (%)** | **AUC (%)** |
|---|---|---|---|---|
| **1** | 91.90 | 91.91 | 93.39 | 97.49 |
| **2** | 93.16 | 92.91 | 94.50 | 98.43 |
| **3** | 96.71 | 96.42 | 97.37 | 99.08 |
| **4** | 92.15 | 91.42 | 93.76 | 97.50 |
| **5** | 92.64 | 92.36 | 94.07 | 97.84 |
| **Mean ± SD** | 93.31 ± 1.75 | 93.00 ± 1.78 | 94.62 ± 1.42 | 98.07 ± 0.61 |

The F1-score of the combined classification for 1974 images was 91.15% for NORM and 94.63% for TUM. As illustrated in Fig. 6, the confusion matrix showed that 680 normal images and 1162 tumor images were correctly classified, while 61 normal and 71 tumor images were misclassified. From these results it can be concluded that the saved model had a good generalization ability on an independent dataset, without the need to train it further.

**Fig. 6.**
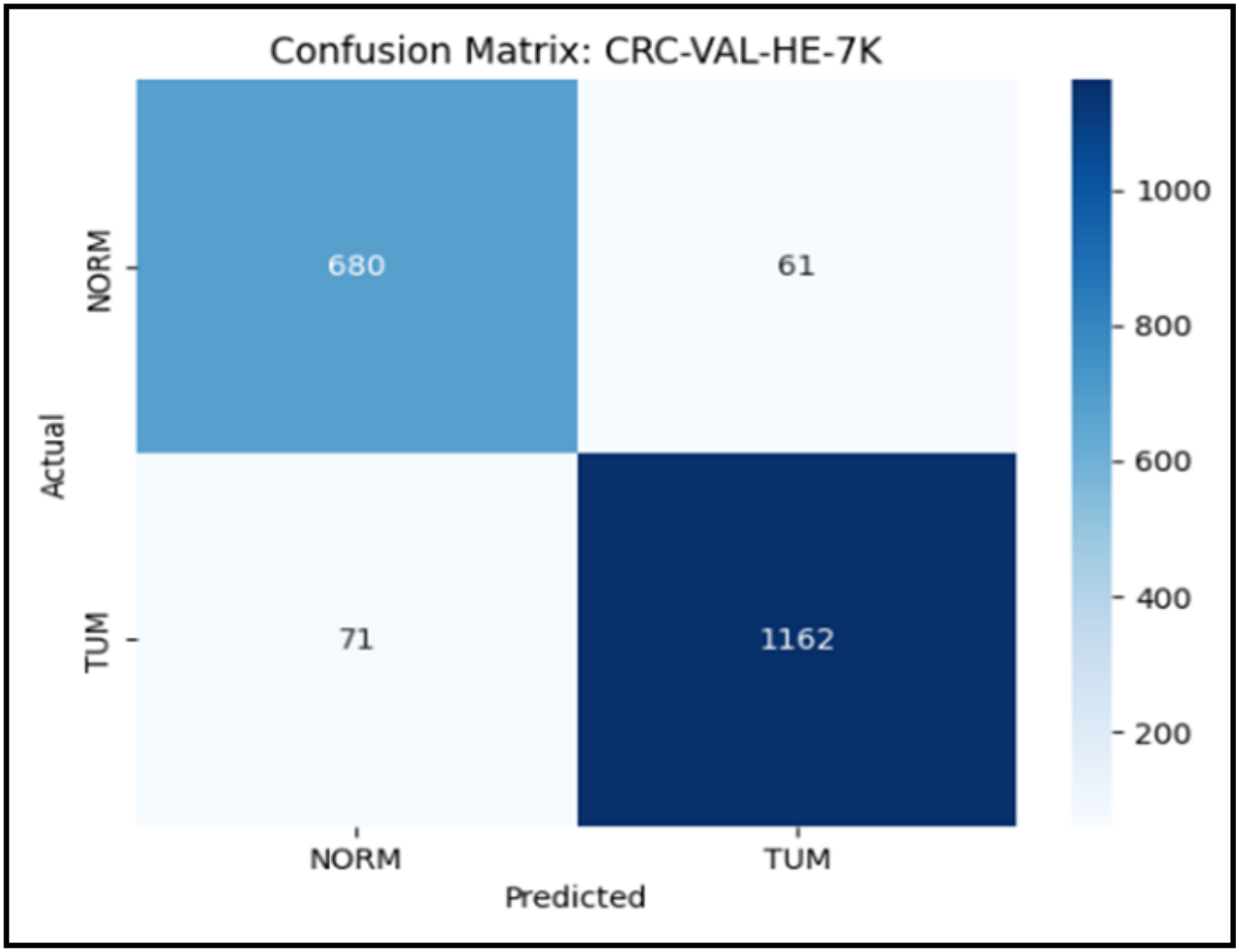
Confusion Matrix Showing the Ability of Classification of Normal (NORM) and Tumor (TUM) Histopathological Images by the CNN Model without Training

The model was also trained independently in each fold of a 5-fold cross-validation experiment on CRC-VAL-HE-7K. The model achieved a mean accuracy of 96.86% ± 0.24%, balanced accuracy of 96.60% ± 0.43%, F1-score of 97.49% ± 0.38%, and ROC-AUC of 99.57% ± 0.08%. The accuracy for the five folds varied from 96.46% to 97.72%. The relatively small standard deviations suggest low variance across 5 folds. [Table 5]

**Table 5.** Fold-Wise Performance of CNN Model with Retraining on CRC-VAL-HE-7K Dataset.

| **Fold** | **Accuracy (%)** | **Balanced Accuracy (%)** | **F1 score (%)** | **AUC (%)** |
|---|---|---|---|---|
| **1** | 97.72 | 97.11 | 98.20 | 99.47 |
| **2** | 96.46 | 96.08 | 97.18 | 99.67 |
| **3** | 96.71 | 96.83 | 97.34 | 99.66 |
| **4** | 96.46 | 96.08 | 97.18 | 99.50 |
| **5** | 96.95 | 96.89 | 97.55 | 99.54 |
| **Mean ± SD** | 96.86 ± 0.24 | 96.60 ± 0.43 | 97.49 ± 0.38 | 99.57 ± 0.08 |

Overall, the obtained results showed that the model had good classification accuracy and stability with different partitions of the training and testing sets.

## 5. Conclusion

This research proposed a Convolutional Neural Network (CNN) based method for classification of histopathology images as Normal (NORM) or Tumor (TUM) for colorectal cancer. The main aim of the study was focused on the efficiency of deep learning methods in distinguishing normal and tumor tissues and to assess the performance of the model by various evaluation methods and datasets. The proposed CNN model showed good classification performance in training, validation and testing. Various maximum epochs were explored to determine a suitable training time for the network. The results showed that more epochs find better model performance up to a certain point, after which there was no considerable improvement of the validation loss. The accuracy of the model during the testing phase was found to be 96.40%, which indicates the model’s capability in distinguishing between normal and tumor histopathological images.

Moreover, external validation with the CRC-VAL-HE-7K dataset yielded an accuracy of 93.31% and an ROC-AUC of 98.07%, which indicates that the model’s good classification performance can be maintained on a new dataset. The five-fold cross validation experiment with model retraining also validated the consistency of the proposed approach with a mean accuracy of 96.86%, mean balanced accuracy of 96.60%, mean F1 score of 97.49%, and mean ROC-AUC of 99.57%. The change across the folds was relatively low, denoting stability with the cross-validation setting. In addition, the evaluation based on the LC25000 dataset yielded an ROC-AUC of 0.970, demonstrating good discriminative ability between normal and tumor tissues. The accuracy of the classification was, however, 66.20% and the tumor sensitivity was 32.40% and normal specificity was 100%. These results also revealed a difference between the power of the model to discriminate between the two classes and its actual classification performance at the set decision threshold. Overall, the experimental results show that CNNs are promising deep learning approaches for histopathological image classification. The proposed methods can be used as a starting point for future studies in automated histopathological image analysis and computer-assisted cancer detection.

## 6. Future Scope

The proposed CNN model had good results, however there are some improvements and research viable toward increasing the classification performance, generalization and applicability in practice. An important direction for future research is to enhance the sensitivity of the model for detection of tumor samples. The larger and more diverse histopathological image datasets, which are collected from different medical institutions, can be used to further evaluate the model. This evaluation would be useful to see if the model can be generalized for different staining methods, preparation methods, image acquisition, and patient populations. The other significant direction is the incorporation of explainable AI tools like Gradient-weighted Class Activation Mapping (Grad-CAM) to create visualizations of the areas in the histopathological images that impact the models’ predictions. (Suara et al., 2023) This would make the images easier to interpret and better understand the features that are correlated with the normal and tumor classification. A system of this kind might be able to make classification predictions and explain the predictions visually to assist pathologists in their assessment. However, it would require a large number of clinical validations and expert assessment to consider its use in real world clinical settings. To summarize, CNN-based approach is a promising approach for automated classification of normal and tumor histopathological images. Incorporating explainability, further improving the sensitivity of tumors, model generalization, and extensive external validation are some areas that could be explored for the development of more robust and effective deep learning-based tools for histopathological image analysis.

